# Learnings from Knowledge-Driven Gene Selection with Large Language Models for Cancer Research

**DOI:** 10.64898/2026.12.08.772165

**Authors:** Moritz Fröhlich, Marvin Hofer, Alessandra Franceschi, Chiara Molinari, Markus Kreuz, Paola Ulivi, Maria Bencivenga, Jan Ewald

## Abstract

In precision oncology, data-driven feature selection (FS) on high-dimensional gene expression data tends to overfit and rarely yields generalizable biomarkers. Large language models (LLMs), trained on much of the biomedical literature, are a scalable source of prior knowledge for FS. Whether LLMs can select predictive genes without access to the data has not been systematically tested. We benchmarked nine open- and closed-weight LLMs of various sizes, four of them also with retrieval-augmented generation (RAG) on cancer research publications, as purely knowledge-driven gene selectors. Given only a cancer type, a clinical outcome and the number of genes, each model returned a ranked gene list, evaluated on The Cancer Genome Atlas (TCGA) gene expression data for 32 cancer types and four outcomes against random genes, data-driven forward selection and gene lists of five cancer experts. Across 19,890 responses, fewer than 1% of gene symbols were invalid or hallucinated. The selected genes were on average more predictive than random genes and comparable to the expert lists. Performance depended more on outcome and cancer type than on model size. Literature context improved every tested model, raised the share of selections significantly better than random from 13% to 20% and made answers more consistent. LLMs can thus serve as scalable, explainable and data-independent knowledge sources for gene selection, whose value depends on the literature they draw on rather than on model size. This makes them promising building blocks for hybrid and agentic biomarker discovery. We release all responses and evaluations as a reusable resource.

## INTRODUCTION

Precision medicine aims to tailor prevention, diagnosis and therapy to the molecular and clinical characteristics of the individual patient rather than to the average patient of a disease group ^1^ and oncology has become its prominent field of application. Cancer arises from the body’s own cells, which acquire genetic and epigenetic alterations that disable the control of proliferation, enable tissue invasion and escape immune system ^2^. Because these alterations differ between tumor entities, between patients and even within a single tumor, cancer is perhaps the most heterogeneous disease, and effective treatment increasingly depends on characterizing each tumor individually ^3^. Cancer is one of the most pressing health issue worldwide with an estimated 20 million new cases and 9.7 million deaths in 2022, and a further strong increase projected until 2050^4^.

Biomarkers, i.e. measurable molecular characteristics such as gene mutations, transcript levels or protein abundances, are the cornerstone of this personalized approach ^5^. They support early diagnosis, prognosis of disease progression and the choice of the most suitable therapy. An example is the discovery of the BCR-ABL1 fusion gene in chronic myeloid leukaemia which enabled the development of the targeted inhibitor imatinib and turned a lethal disease into a manageable condition ^6^. Similarly, HER2 overexpression identifies breast cancer patients who benefit from trastuzumab ^7^. Prognostic gene expression signatures such as the 70-gene MammaPrint signature ^8^ can spare low-risk patients from chemotherapy without compromising survival ^9^, thereby improving quality of life and, lastly, drastically reducing healthcare costs by avoidance of ineffective treatments.

With the advent of high-throughput technologies such as next-generation sequencing, together with landmark projects such as The Cancer Genome Atlas (TCGA) ^10^, the number of biomarker publications has grown rapidly. However, only a small fraction of proposed biomarkers ever reaches clinical practice: of more than 150,000 papers describing thousands of biomarker candidates, fewer than 100 had been validated for routine clinical use by 2011^11^. Reasons include small and biased cohorts, methodological flaws, confounding and missing independent validation ^12^. Gene expression signatures in particular have been shown to be unstable: signatures derived from different subsets of the same cohort share few genes ^13,14^, and even randomly drawn gene sets have been shown significantly associated with breast cancer outcome ^15^. At the same time, the sheer volume of literature makes it impossible for a single expert to read and integrate all relevant data and publications for a cancer type of interest, let alone to transfer insights across related cancer entities ^16^.

Computationally, biomarker discovery from omics data can be formulated as a feature selection (FS) problem. A typical transcriptome profile measures more than 20,000 genes, whereas cohorts rarely exceed a few hundred patients. In this *p ≫ n* setting, predictive models suffer overfitting to noise or cohort biases, and FS is required to identify a small subset of predictive features that represent biomarker candidates ^17,18^. Commonly used FS strategies are data-driven and combine three types of information: (a) feature-to-outcome information, as used by wrapper methods such as forward or backward selection ^19^ or embedded methods such as the LASSO ^20^; (b) feature-to-feature information, as used by correlation-based or redundancy-aware filters such as Minimum Redundancy Maximum Relevance (mRMR) ^21^; and (c) feature-to-itself information, such as filtering for genes with the highest variance. All of these strategies select features that are optimal *for the studied data set*. Even with nested cross-validation schemes that avoid selection bias ^22^ and with batch correction ^23^, the “best” features on one cohort are unlikely to be the best biomarkers on unseen data or independent cohorts, because they also capture cohort-specific noise, technical artifacts and confounders ^12,14^.

Knowledge-driven FS, which selects features based on prior biological and clinical knowledge rather than on the data at hand, offers a complementary route. Manually curated, literature-based gene sets can outperform data-driven selection ^24^, and knowledge bases such as the Gene Ontology ^25^ or KEGG ^26^ have been used to guide FS ^27^. However, manual curation does not scale, and structured knowledge bases require continuous maintenance and only partially reflect the current literature.

Large language models (LLMs) are trained on vast text corpora that include a large share of the scientific literature and have been shown to encode substantial clinical knowledge ^28,29^. In cancer research, LLMs have been evaluated as decision support for molecular tumor boards ^30^ and for the identification of cancer driver genes ^31^. In single-cell and multi-omics analysis, LLM-derived gene embeddings obtained from textual gene descriptions perform competitively with models trained on expression data ^32^.

LLMs have also been used directly for FS. Beyond the biomedical domain, LMPriors ^33^ and LLM-Select ^34^ showed that LLMs can rank tabular features by relevance based solely on feature names and a task description, competing with data-driven methods on low- to medium-dimensional data sets. Li et al. ^35^ compared text-based and data-augmented LLM-based FS and found text-based selection to be advantageous, including for survival prediction in lung adenocarcinoma. In the biomedical domain, LLMs have been integrated into data-driven pipelines, e.g. by providing gene-specific penalty factors for the LASSO on cancer gene expression data (LLM-Lasso) ^36^, by acting as knowledge-injecting operators in evolutionary FS on clinical data ^37^, or by prioritizing candidate genes from transcriptomic modules ^38^. More broadly, LLMs are increasingly used to extract and integrate biomedical knowledge from publications, e.g. for structured information extraction from scientific text ^39^, for answering genomics questions with access to National Center for Biotechnology Information (NCBI) resources ^40^, and for gene annotation, where LLMs can propose functional names for gene sets ^41^ and self-verify them against domain databases ^42^. At the same time, LLMs without context and evaluation are prone to hallucination ^43^, which in this context includes inventing non-existent genes or literature references ^38^.

Since LLMs are trained, among other corpora, on biomedical publications, they indirectly integrate both current and historic knowledge of cancer research, potentially across cancer entities that a single human expert would not oversee. Yet, it remains unexplored whether this knowledge can be used for purely knowledge-driven FS. All existing LLM-based FS approaches provide the candidate feature list to the model and are therefore restricted to low-dimensional data or require one query per feature, which is costly for *>*20,000 genes ^34^. Moreover, most approaches combine the LLM with data-driven components, so the contribution of the LLM’s own knowledge is difficult to isolate. It is therefore unclear (i) whether LLMs have learned a valuable, state-of-the-art representation of biomedical science or whether they require additional curated context to identify biomarkers, and (ii) whether they are capable of knowledge-driven FS for precision medicine tasks in cancer research at all.

To close this gap, we present a systematic benchmark of LLMs for knowledge-driven FS in disease diagnostic and prognosis on gene expression data. In contrast to previous work, the LLMs receive neither data nor candidate feature names, but only a description of the cancer type and the clinical target, and are asked to name the *k* most predictive genes, which mimics the consultation of a domain expert. Our contributions are:

- A systematic benchmark of a broad range of LLMs covering different model sizes and families as well as open- and closed-source models, using the TCGA pan-cancer gene expression data ^10,44^, which has been heavily analyzed in the past, as test scenario, with 4 clinical staging and outcome targets across 32 cancer types and varying numbers of selected genes *k*.
- An error and similarity analysis across nearly 20,000 LLM responses, quantifying hallucinated or invalid gene symbols and the consistency of selected gene sets within and across models.
- A comparison of LLM-based FS to data-driven forward selection, random gene selection and the selections of five cancer research experts, providing a direct human reference for knowledge-driven FS.
- An analysis of the impact of providing curated context from cancer research publications to the LLMs, showcasing the potential of retrieval-augmented generation (RAG) and agentic approaches ^45^.

## MATERIAL AND METHODS

We test whether LLMs can act as purely knowledge-driven feature selectors (Figure 1). Mimicking the consultation of a domain expert, an LLM receives only the cancer type, the clinical outcome and the number of requested genes *k*; it sees neither patient data nor the list of measured genes. The returned gene symbols are then evaluated on TCGA gene expression data, which is well suited as a test set: it is rich, has been analyzed in many publications that are likely part of the LLMs’ training corpora, and its cancer and outcome types differ strongly in the depth of prior biomarker research. We compare nine LLMs of different size and family, open- and closed-weight, four of them additionally with context retrieved from cancer research publications (RAG), against randomly chosen genes, data-driven forward selection and gene lists of five cancer research experts. In total, we queried 102 combinations of cancer type and outcome for *k* ∈ {1, 3, 5, 10, 20}, three times each, yielding 19,890 LLM responses (13,770 without and 6,120 with literature context). We refer to each combination of cancer type, outcome and *k* as a *task*. Code is available at https://github.com/ScaDS/LLM-based-FeatSel-on-Omics, preprocessed data, all LLM responses and results at Zenodo https://doi.org/10.5281/zenodo.24717672.

**Figure 1:**
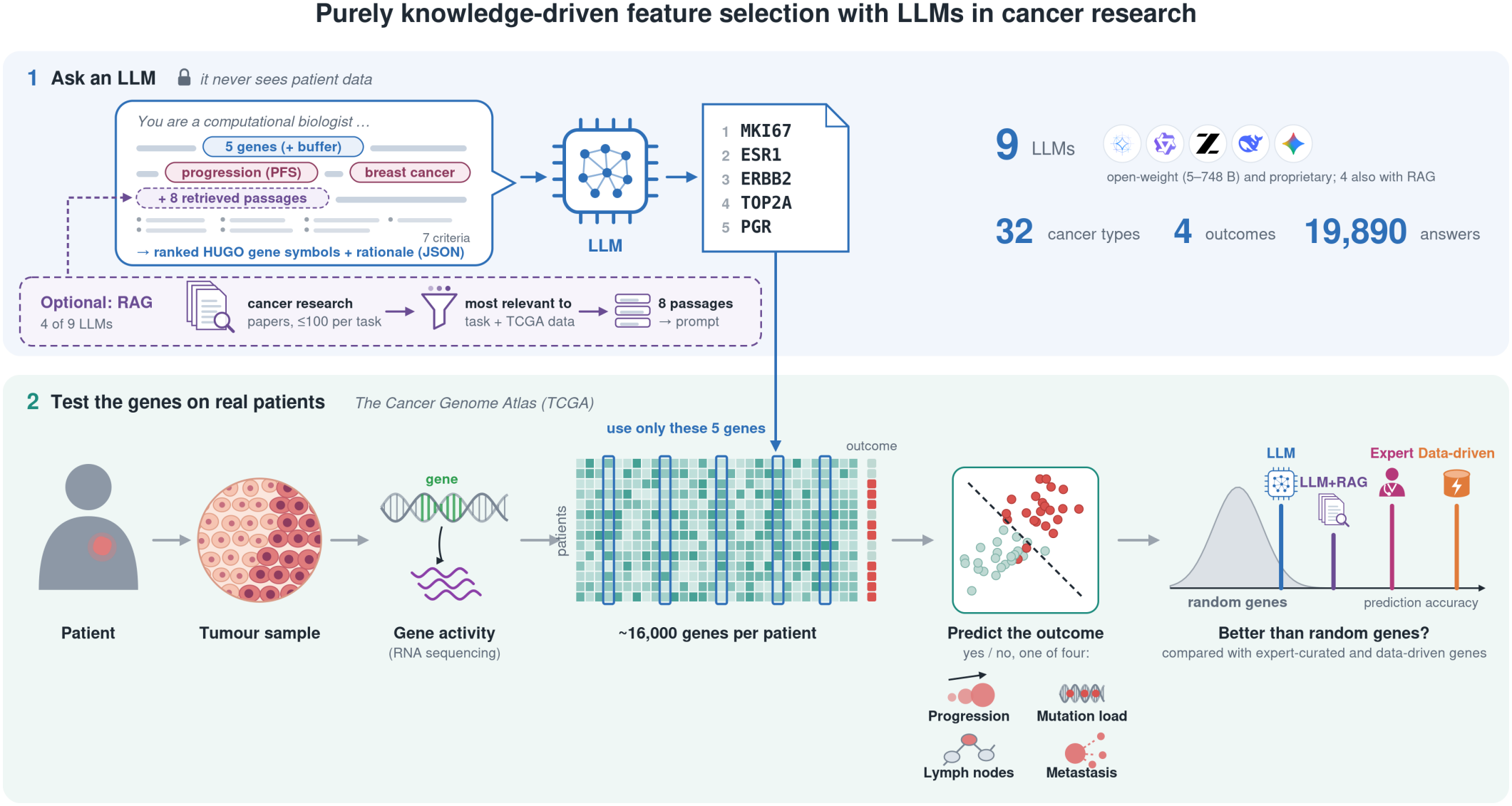
Study design. **(1)** An LLM receives only the cancer type, the clinical outcome and the number of genes *k* and returns a ranked gene list; the dashed box marks the optional RAG condition, in which retrieved literature passages are added to the prompt. **(2)** The returned genes (blue frames) are used to predict the outcome from TCGA expression data, and the prediction accuracy is compared with random gene sets (gray distribution), expert-curated lists and data-driven forward selection.

### The Cancer Genome Atlas (TCGA) as test set for biomarker discovery

We used bulk RNA-seq data of the TCGA PanCancer Atlas ^10,44^, obtained originally via cBioPortal ^46,47^, which groups the TCGA cohorts into 32 cancer types. The here used version was previously retrieved and preprocessed for benchmarking our framework AUTOENCODIX for biological representation learning ^48^ and is archived via Zenodo https://doi.org/10.5281/zenodo.15518831. Each data set contains the expression of 16,239 genes after removal of genes with missing symbols or missing expression measurements; sample sizes range from 9 to 1,082 patients (median 253). We selected four clinically relevant diagnostic staging and outcome variables^1^ that are available for many cancer types and binarized each of them:

- *Progression-free survival (PFS)*: progression versus no progression at the last follow-up.
- *Tumour mutational burden (TMB)*: number of nonsynonymous mutations per megabase, split at two thirds of the within-cancer distribution (upper third = high TMB).
- *Pathological node stage (N-stage)*: N0 versus any lymph node involvement (N1 or higher).
- *Pathological metastasis stage (M-stage)*: M0 versus distant metastasis (M1 or higher).

Samples with unknown stage (NX, MX, unknown) were removed. This yields 31 data sets for PFS, 32 for TMB, 21 for N-stage and 18 for M-stage, i.e. 102 combinations of cancer type and outcome. Three combinations with fewer than three samples in the minority class (M-stage of Head and Neck Cancer and Undifferentiated Stomach Adenocarcinoma, N-stage of Seminoma) were excluded from the evaluation, leaving 99. A detailed breakdown of sample sizes per combination and outcome class distribution is available in Supplementary Table 1.

### Forward-selection, random baseline and expert baseline

All gene sets, whether selected by LLMs, experts, at random or by forward selection, are evaluated with the same classifier and the same cross-validation folds. We standardize features per combination individually and before creating cross validation splits. We use an L2-regularized logistic regression with balanced class weights (scikit-learn defaults with increased iterations *max_i_ter* = 10000^49^) and report the area under the receiver operating characteristic curve (ROC-AUC) in stratified *k*-fold cross-validation. The number of folds is 5 for data sets with at least 100 samples, 4 for 50–99 and 3 for fewer than 50 samples, and never exceeds the size of the minority class. Folds are seeded per data set, so all methods and models are compared on identical splits.

#### Random baseline

Randomly drawn gene sets can be strongly predictive for outcome prediction in gene expression data ^15^. For every data set and *k*, we drew 15 random gene sets of size *k*, which form a reference against which all other methods are compared.

#### Forward selection

As a data-driven reference, we ran sequential forward selection ^19^ on every data set: starting from an empty set, the gene that maximizes the cross-validated AUC is added in each step, scanning all 16,239 genes, until 20 genes are selected (mlxtend ^50^). Because the genes are chosen on the full data set, forward selection is optimistic by design ^22^. It serves as a data-driven reference illustrating the predictive potential of gene combinations optimized for the respective data set, rather than as an unbiased estimate of predictive performance on unseen data.

#### Expert baseline

Five cancer research experts were surveyed in the same format as the LLMs, without access to the data: for a cancer type and outcome, they provided a ranked list of up to ten genes (HUGO symbols) with a short rationale per gene (example task in Supplementary Box S1). Experts were recruited based on our previous cooperation and represent by design a mixture of career phase, specialization and background in computational biology. We obtained 18 lists for 14 combinations in five cancer types (breast, prostate, non-small cell lung, esophagogastric cancer and esophagogastric adenocarcinoma); some combinations were answered by two experts. Each list is evaluated at every *k* up to the number of its genes found in the data.

### Querying LLMs for knowledge-driven feature selection

The LLMs receive no data and no list of available genes, so they must also produce valid gene symbols on their own. One prompt template per outcome (Figure 1; full templates in Supplementary Boxes S2–S6) assigns the role of a computational biologist, names the cancer type and the outcome, and lists seven selection criteria focused on bulk tumor RNA-seq. It asks for a ranked list of HUGO gene symbols with a short rationale each, returned as JSON that is enforced by a JSON schema in the request. To compensate for symbols that cannot be matched to the data, the LLM is asked for *k* plus a buffer of 1, 2, 3, 5 and 10 genes for *k* = 1, 3, 5, 10 and 20, and the first *k* matched genes are evaluated.

Every combination of model, cancer type, outcome and *k* was queried three times with the provider’s default sampling settings. Queries are run in two modes: from the LLM’s parametric knowledge alone (all models), and with RAG (four selected models), where passages from cancer research publications on the respective combination of cancer type and outcome are added to the same prompt (see Section Building LLM context from cancer research publications). For cost reasons, RAG was run for four models covering a broad size range.

We selected nine LLMs (Table 1): five models of the Gemma 4 family from 5.1 to 31 billion parameters to study the effect of model size within one family, open-weight models of other families up to 748 billion parameters, and Gemini 3.1 Pro as a closed-weight frontier model. The open-weight models were accessed via the LLM service of ScaDS.AI (https://llm.scads.ai) or run locally with Ollama, Gemini via OpenRouter.

**Table 1:**
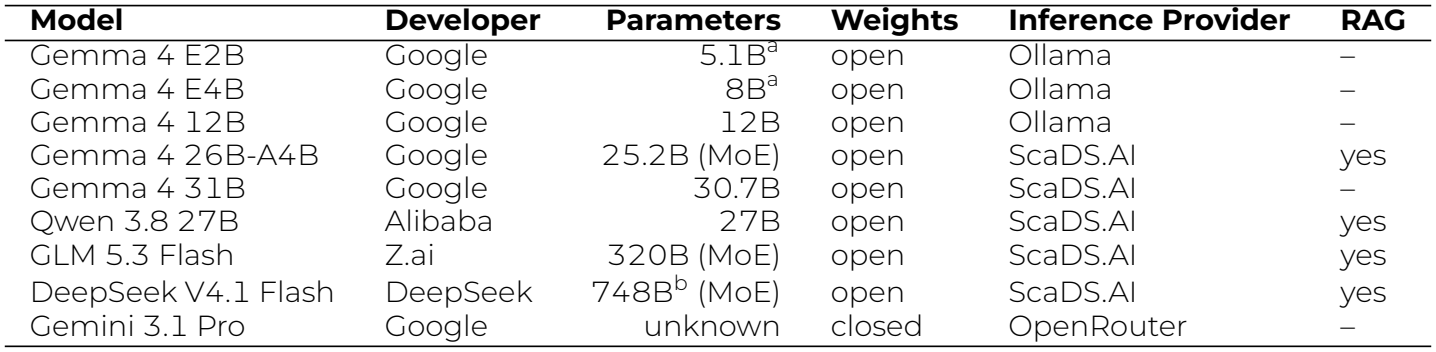
Benchmarked LLMs. Parameters: total parameter count (MoE: mixture of experts). ^a^ Including per-layer embeddings. ^b^ 552B backbone plus 196B Engram conditional memory parameters.

Before the evaluation, every returned symbol is upper-cased and matched to the columns of the data set. Symbols that do not match are looked up in the HGNC reference ^51^ and replaced by the current approved symbol when they are an alias or a previous symbol, or when an approved symbol can be extracted unambiguously from the string (e.g. “MKI67 (Ki-67)”), provided that symbol is a column of the data set. An alias duplicate (e.g. HER2 after ERBB2) is dropped during HGNC resolution so the next buffer gene moves up, but a symbol repeated verbatim keeps its slot in the first k and is only merged at cross-validation, so that answer is evaluated on fewer than k genes. No further correction is applied, so invalid symbols, for example protein instead of gene names or names that do not follow HGNC conventions for non-coding RNAs, remain unmatched and are absorbed by the buffer.

### Building LLM context from cancer research publications

To investigate whether access to relevant cancer research publications improves knowledge-driven FS beyond the LLMs’ parametric knowledge, we extended our standard approach with RAG. We first collected publications for each combination of cancer type and outcome and subsequently provided relevant passages from these publications as additional context to the LLMs.

#### LLM-assisted literature retrieval

To automate the literature search that a domain expert would otherwise perform manually, we employed an LLM-assisted retrieval pipeline. For each of the 102 combinations of cancer type and outcome, we defined a search objective specifying the cancer type, the clinical outcome and the type of evidence sought. Specifically, we aimed to identify publications investigating associations between bulk tumor gene expression and the respective clinical outcome in human patients, rather than associations based on other molecular measurements, such as mutations, methylation, copy-number alterations or protein abundance.

An LLM (gpt-4o-mini) was instructed to generate six to ten search queries per round, incorporating relevant medical terminology and synonyms. Each query was submitted to PubMed and OpenAlex, with up to 20 records returned per source and query. The searches were conducted from 4 to 17 November 2026 without restrictions on publication year. Based on the titles and abstracts of publications with available abstracts, the LLM (temperature 0) assessed their relevance with respect to five weighted criteria: the cancer type (0.30), the clinical outcome (0.30), gene expression (0.20), human tumor tissue (0.10) and evidence for individual genes or gene signatures (0.10). Publications were additionally classified as direct, supporting or background evidence.

After each intermediate search round, the LLM assessed the coverage of the collected literature and, if necessary, generated additional queries to address gaps. The search was limited to three rounds and 24 source-specific queries, targeting 100 publications across both sources for each combination of cancer type and outcome. All combinations exhausted the query budget within two rounds, and the publication target could be exceeded.

Duplicate publications were merged based on normalized DOIs and PMIDs across all combinations, while relevance was assessed separately for each combination. Full-text retrieval during the search was restricted to publications with cancer type and outcome scores of at least 0.5 each and an overall relevance score of at least 0.4. All scored publications were exported together with their relevance scores, with additional attempts to retrieve open-access PDFs. Available PDFs were converted to Markdown using Docling; otherwise, previously retrieved full texts or abstracts were retained. Further implementation details and prompts are provided in the code repository. This resulted in a literature collection for each combination of cancer type and outcome, assembled prior to and independently of the gene-selection requests.

#### Retrieval-augmented gene selection

To make the collected literature accessible to the LLMs during FS, we used RAG ^45^. Instead of providing the entire literature collection with each request, we retrieved the passages most relevant to the gene-selection task. Using LlamaIndex, the abstracts and available full texts were split into passages of 512 tokens with an overlap of 64 tokens and embedded using BAAI/bge-small-en-v1.5^52^. For each gene-selection request, passages were ranked according to their semantic similarity to the request, considering only publications collected for the corresponding combination of cancer type and outcome. Up to eight passages, with at most one passage per publication, were retrieved and added to the standard gene-selection prompt.

The additional literature context was the only modification to the standard LLM-based FS approach. The models, gene-selection instructions, requested numbers of genes, number of repetitions and evaluation procedure remained unchanged. In particular, the LLMs still had no access to the patient-level data or the list of measured genes. This allowed us to directly compare gene selections based on the LLMs’ parametric knowledge alone with selections supported by explicitly retrieved scientific literature.

### LLM response analysis

#### Missing genes

Every returned string that is not a column of the data set as written is classified against HGNC into one of four categories: (1) valid approved symbol that is not measured in the TCGA data, (2) synonym or deprecated symbol, (3) valid symbol in a malformatted string, and (4) invalid or hallucinated symbol. Strings of categories (2) and (3) can be rescued by the symbol matching described above; we report the strings that remain missing after it.

#### Similarity of gene selections

We compare the top-*k* gene sets of two answers *A* and *B* with the Jaccard index:

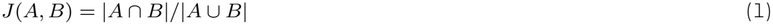

Within-model consistency is the mean *J* over all pairs of repeated answers of a model for the same cancer type, outcome and *k*; cross-model similarity is the mean over all pairs of answers of two models. Both are averaged first within each cancer type and then across cancer types. The selection frequency of a gene is the share of a model’s answers whose top-*k* set contains it, pooled over all outcomes, cancer types and *k*.

#### Performance over the random baseline

For each method and task, we pool the fold AUCs of all its answers (or lists) and compare them with the pooled fold AUCs of the 15 random gene sets by:

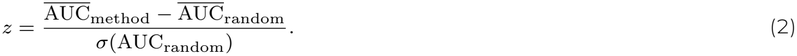

The normalization by the random baseline makes *z* comparable across data sets of different difficulty. Whether a method differs significantly from random selection is tested with a two-sided Mann–Whitney U test ^53^ on the pooled fold AUCs, with Benjamini–Hochberg correction ^54^ at a false discovery rate of 0.05 within each method family (all parametric LLMs, all RAG runs, forward selection, experts). A RAG run and its parametric model share the random null and the cross-validation splits, so they are compared on identical folds.

#### Research volume

As a simple proxy for how intensively a cancer type has been studied, we counted PubMed publications per cancer type with the NCBI E-utilities, combining common synonyms of the cancer type (e.g. “breast cancer”, “breast carcinoma”, “mammary carcinoma”) in a title/abstract search (queried on 5 May 2026).

## RESULTS

### Quality and similarity of LLM-responses for knowledge-driven gene selection

#### Literature context

Across the 102 combinations of cancer type and outcome, the LLM-assisted literature retrieval pipeline collected 10,371 publication–combination assignments, ranging from 41 to 130 publications per combination (median 104; Supplementary Figure S1A). The fewest publications were retrieved for TMB in rare cancer types, such as Non-Seminomatous Germ Cell Tumor, Seminoma and Undifferentiated Stomach Adenocarcinoma. Full texts could be obtained for 2–43% of the publications per combination, while the remaining publications were represented by their abstracts.

Of all publication–combination assignments, 628 (6.1%) were classified by the LLM as directly addressing the combination, 3,268 (31.5%) as supporting evidence and 6,475 (62.4%) as background evidence (Supplementary Figure S1B). Thus, only a small proportion of the collected literature was classified as directly addressing the respective combination of cancer type and outcome. The majority of publications were published after 2010 (Supplementary Figure S1C). The publications have a median document lengths of approximately 30,000 and 50,000 characters for parsed full-text sections and PDF-derived texts, respectively, compared with approximately 2,000 characters for abstracts (Supplementary Figure S1D).

For each gene-selection request in the RAG condition, up to eight semantically relevant passages from distinct publications were retrieved from the corresponding literature collection and added to the standard gene-selection prompt. With a configured passage size of 512 tokens, this corresponds to a nominal context capacity of approximately 4,096 tokens of retrieved literature per request.

#### Missing and hallucinated gene symbols

Although the LLMs never saw the list of measured genes, most returned symbols could be used directly (Figure 2A). Even after HGNC-based resolution, 6.3% of the 164,928 gene strings returned without literature context and 9.5% of the 73,440 strings returned with RAG could not be matched to the data set. Invalid or hallucinated symbols made up only 0.8% of all returned strings in both conditions; the large majority of missing strings (84% without and 90% with RAG) were valid HGNC symbols that are not measured in the TCGA expression matrix, such as FAP or the long non-coding RNA HOTAIR. Hallucination decreased with model size: the two smallest Gemma 4 models returned 2.1–2.5% invalid strings, whereas GLM 5.3 Flash, DeepSeek V4.1 Flash and Gemini 3.1 Pro returned practically none (*≤*0.02%). Literature context did not reduce the number of missing genes but slightly increased it for all four models, mostly through additional valid symbols absent from the TCGA matrix. The pattern of error categories was similar across outcomes (Supplementary Figure S2), with the highest share of hallucinated symbols for M-stage and TMB, and a lower share with RAG for every outcome.

The most frequent invalid strings reflect typical failure modes (Figure 2B): digit errors (MKI66 instead of MKI67), invented variants of existing symbols (VEGFCL) and protein instead of gene names (VIMENTIN). Malformatted strings mostly concern microRNAs (MIR-155), and some alias matches are misleading, e.g. EMT, the abbreviation of epithelial–mesenchymal transition, which HGNC lists as an alias of ITK. Formatting errors and unambiguous synonyms are corrected automatically by our matching, and many remaining invalid symbols could be curated manually; we deliberately refrained from this to benchmark the raw output.

#### Consistency and similarity of gene selections

Repeated queries of the same model returned only partly the same genes (Figure 3A, diagonal). Without literature context, the mean Jaccard index between repeats ranged from 0.26 to 0.70; with RAG, repeats were more consistent and ranged from 0.54 to 0.81. Across models, selections overlapped little (Jaccard 0.07–0.35 without RAG). Similarity was slightly higher within groups of related or similarly capable models, e.g. between the Gemma 4 models of increasing size and among the largest models. The highest cross-model similarity was observed among the four RAG runs (0.38–0.46), whereas a RAG run and its own parametric model overlapped hardly more than unrelated models (0.05–0.22), showing that the provided literature, rather than the model, dominates the selection.

Without RAG, the most frequently selected genes were well-known, intensively studied cancer genes (Figure 3B). The proliferation marker MKI67 appeared on average in 47% of all answers of the parametric models and in up to 91% of the answers of Gemma 4 31B, followed by the T-cell marker CD8A (44%, up to 81% for Gemma 4 26B-A4B), the lymphangiogenic factor VEGFC (42%) and the matrix metalloproteinase MMP9 (39%), irrespective of cancer type and outcome. The small Gemma models preferred other genes, such as ZEB1 (67% of the answers of Gemma 4 E2B) and MYC (60%). Literature context reduced this concentration on single genes; for example, MKI67 dropped from 44% to 5% of the answers of Gemma 4 26B-A4B and from 57% to 21% for DeepSeek V4.1 Flash.

**Figure 2:**
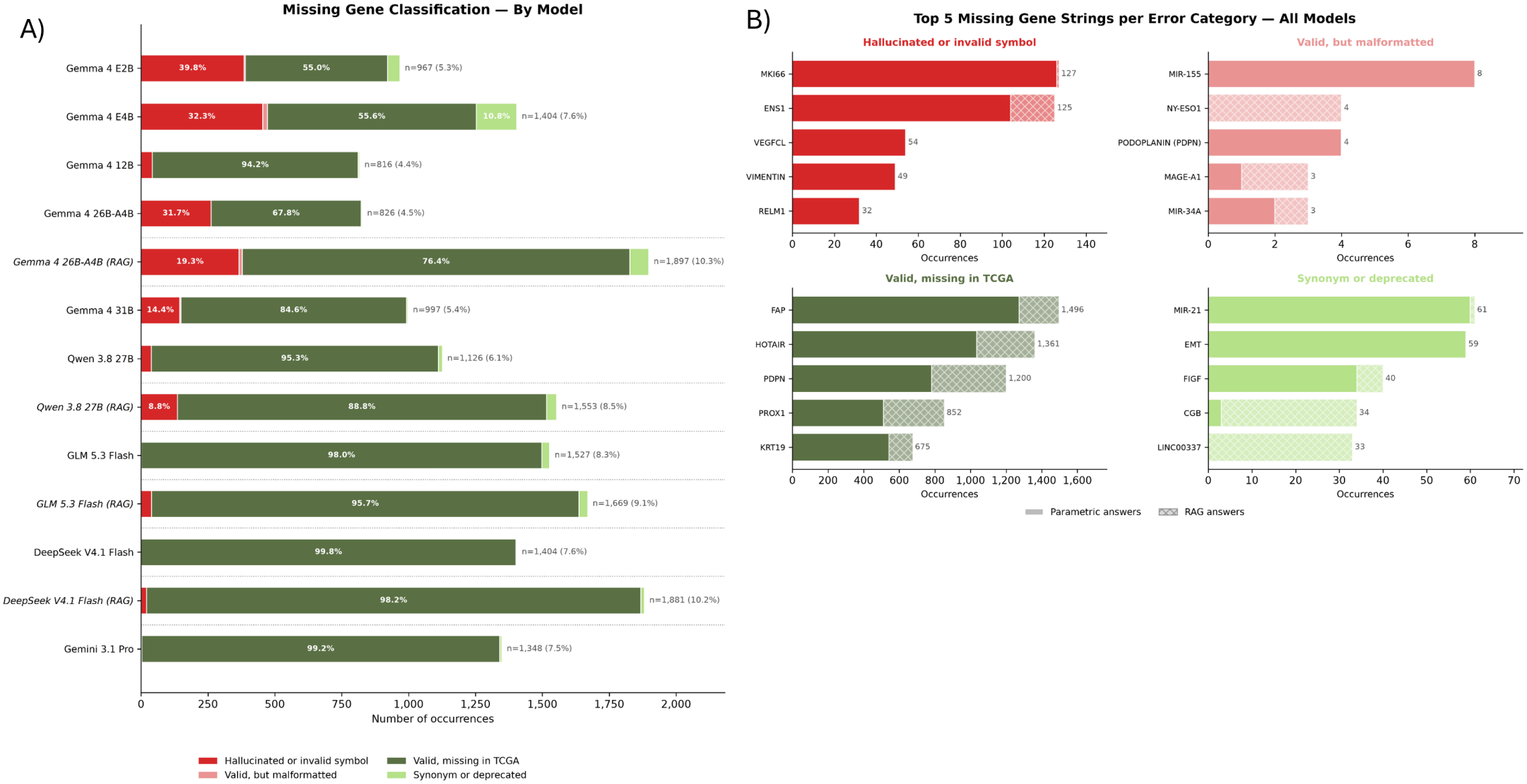
Gene symbols returned by the LLMs that could not be matched to the TCGA data. **A)** Missing gene strings per model, classified against HGNC into hallucinated or invalid symbols, valid but malformatted symbols, synonyms or deprecated symbols, and valid symbols that are not measured in TCGA. Labels give the number of missing strings and their share of all returned strings. RAG runs (italic) are shown directly below their model. **B)** The five most frequent missing strings per category over all models; hatched bar segments: RAG context.

The expert lists overlapped less with each other than the LLM answers did, as expected given that the experts mostly covered different combinations of cancer type and outcome (Supplementary Figure S3). Only CDH1 was chosen by three experts, and MMP9, VEGFA, NOX4 and SOX2 by two. For the same combinations, the LLMs also picked several of the expert genes, but rarely among their most selected genes: CDH1 and VEGFA were chosen in about 20% of the parametric answers and MMP9 in 44%, whereas genes such as ARID1A, CDX2, CXCL5, SMAD4 or POLE, which experts selected repeatedly, appeared in fewer than 0.2% of the LLM answers.

### Performance of knowledge-driven gene selection in cancer research

#### Outcome, number of genes and model size

As expected, data-driven forward selection performed best (Figure 4A). Averaged over cancer types, its genes exceeded the random baseline by *z* = +1.7 to +3.3 for all outcomes and *k*, and they were significantly better than random in 94% of all tasks. Its advantage grew with *k*, from a mean *z* of 1.9 for a single gene to 3.0 for 20 genes.

LLM-based selection achieved much smaller and mixed gains. The parametric models selected genes significantly better than random in 13% and significantly worse in 7% of their tasks; with RAG, these shares were 20% and 8%. The outcome mattered more than the model. M-stage was the most difficult outcome: nearly all models selected genes that performed worse than random on average (mean *z* = *−*0.15 without, *−*0.17 with RAG), and the expert lists did not consistently improve on random selection either. N-stage was close to random without literature (0.00) and improved with RAG (0.13). The clearest gains were obtained for PFS and TMB (0.20 and 0.23 without, 0.31 and 0.32 with RAG), reaching up to +0.6 for single models, mostly for small *k* of 1 to 5. In contrast to forward selection, the advantage of the LLM genes over random genes decreased with *k* (without RAG from 0.16 at *k* = 3 to 0.03 at *k* = 20; with RAG from 0.30 at *k* = 1 to 0.09), i.e. the first-ranked genes were the most informative ones.

Literature context improved every model with a RAG run (mean *z* +0.07 to +0.11 on identical tasks), mainly for N-stage (+0.17), PFS (+0.09) and TMB (+0.08), but not for M-stage. Among the parametric models, Gemini 3.1 Pro performed best (mean *z* = 0.19) and the two smallest Gemma 4 models worst (0.02 and 0.04). Model size was only a weak factor overall (Figure 4B; Spearman *r*^2^ = 0.30): performance increased within the Gemma 4 family, but the much larger GLM 5.3 Flash (320B) and DeepSeek V4.1 Flash (748B) did not outperform Gemma 4 31B (0.14 and 0.11 vs. 0.16). The size effect depended on the outcome (Supplementary Figure S5): it was strong for PFS (*r*^2^ = 0.91), absent for M-stage and TMB (*r*^2^ *≤* 0.10) and anti-correlation for N-stage, where larger models performed slightly worse (*r*=-0.79 and *r*^2^ = 0.62).

**Figure 3:**
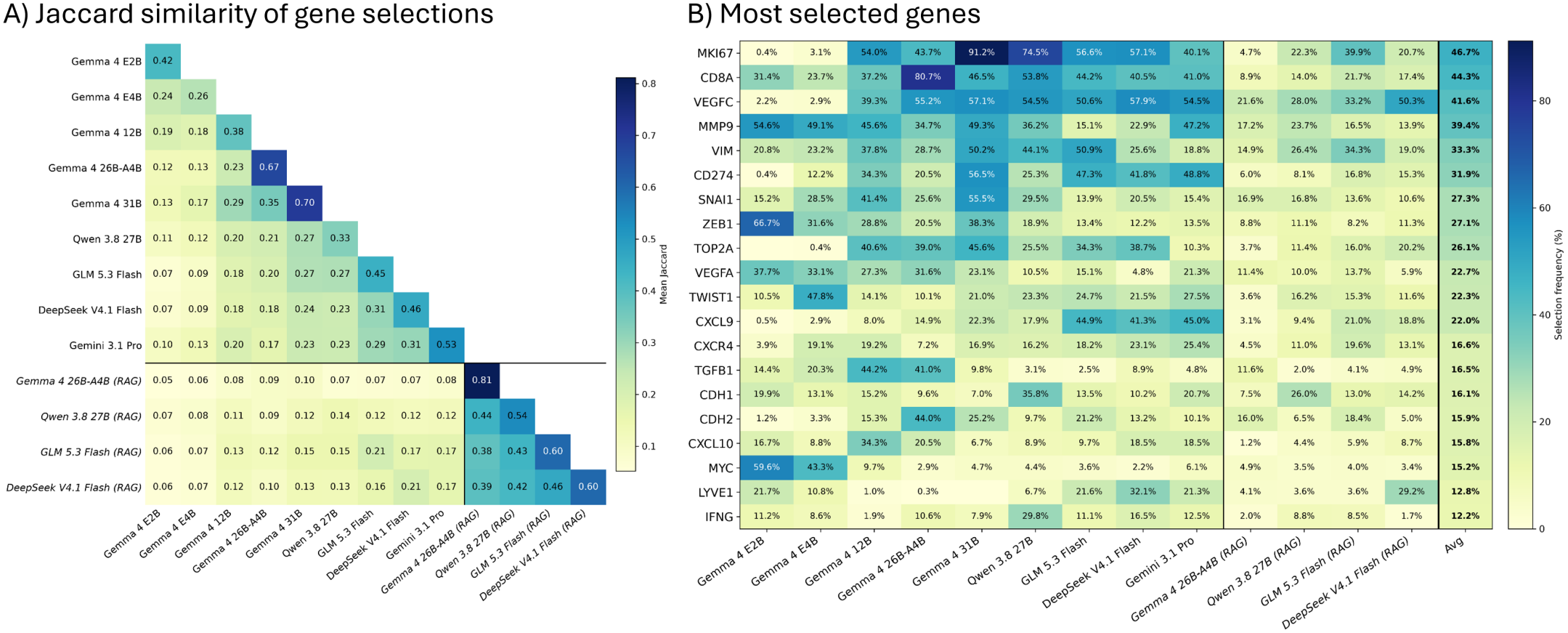
Consistency and overlap of LLM gene selections. **A)** Mean Jaccard index of the top-*k* gene sets between all answers of two models for the same cancer type, outcome and *k*, averaged over cancer types and pooled over outcomes and *k*. The diagonal shows the consistency between repeated queries of the same model. RAG runs are shown in a separate block below the line. **B)** The 20 genes most frequently selected by the parametric models: share of a model’s answers whose top-*k* set contains the gene, pooled over all cancer types, outcomes and *k*. “Avg” is the mean over the nine parametric models.

#### Comparison with cancer research experts

The expert lists showed the same limitation of purely knowledge-driven selection (Figure 4A, Supplementary Figure S4). Of 104 evaluated tasks (expert lists at each *k*), only 7 were significantly better than random and 1 significantly worse, and for most combinations the expert genes performed on a similar level as the LLM genes. For some problems, however, experts clearly outperformed the LLMs. The list of Expert 4 for TMB in Esophagogastric Adenocarcinoma was significantly better than random for every *k* and approached forward selection, and the same expert also exceeded the LLMs for TMB in Esophagogastric Cancer (*z* = 0.56 vs. *−*0.23), albeit not significantly. Expert 2 exceeded the LLMs for PFS in Prostate Cancer (*z* = 0.88 vs. 0.42), and Expert 1 for M-stage in Esophagogastric Cancer (*z* = 0.45), the only expert M-stage problem with a clearly positive score.

#### Cancer type and research volume

Since LLMs are trained in part on the scientific literature, and the research volume differs by almost two orders of magnitude between cancer types (from about 6,400 PubMed publications for Seminoma to 424,000 for Breast Cancer), we asked whether better-studied cancer types yield better gene selections. Performance per cancer type showed a similar mixture as per outcome (Figure 5A, Supplementary Figure S6). For some cancer types, such as Endometrial Cancer, Glioma and Breast Cancer, nearly all models selected genes better than random, whereas for Hepatobiliary Cancer all models performed worse than random, both without (mean *z* = *−*0.41) and with RAG (*−*0.42), despite a large research volume. Literature context changed the picture for several cancer types (Figure 5B): averaged over the four RAG models, the mean *z* improved strongly e.g. for Renal Clear Cell Carcinoma (*−*0.12 to 0.53) or Adrenocortical Carcinoma (0.36 to 0.94) and Ovarian Epithelial Tumor (0.16 to 0.60), whereas it decreased for others, e.g. Ocular Melanoma (0.17 to *−*0.39) and Leukemia (0.45 to 0.06). Neither performance nor the improvement by RAG was clearly related to the number of PubMed publications: the trend was weak without RAG (*r*^2^ = 0.09, *p* = 0.10) and absent with RAG (*r*^2^ < 0.01, *p* = 0.77). Together with the expert results, this suggests that a larger quantity of research does not by itself translate into established biomarkers with strong prognostic value.

## DISCUSSION

We benchmarked nine LLMs as purely knowledge-driven feature selectors for disease staging and prognosis on TCGA gene expression data, covering 32 cancer types, four clinical outcomes and up to 20 candidate genes, and compared them with random genes, data-driven forward selection and five cancer research experts. Three findings stand out. First, LLMs reliably produce valid gene symbols without seeing the data: fewer than 1% of the returned symbols were invalid, and most unmatched genes were valid genes absent from the expression matrix. Second, their selections are only modestly better than random genes: they were significantly better in 13% of the tasks, and 20% with literature context, with a strong dependence on outcome and cancer type, while forward selection was better in 94%. Third, the experts did not systematically outperform the LLMs, which points to a limitation of knowledge-driven selection itself rather than of the models alone.

**Figure 4:**
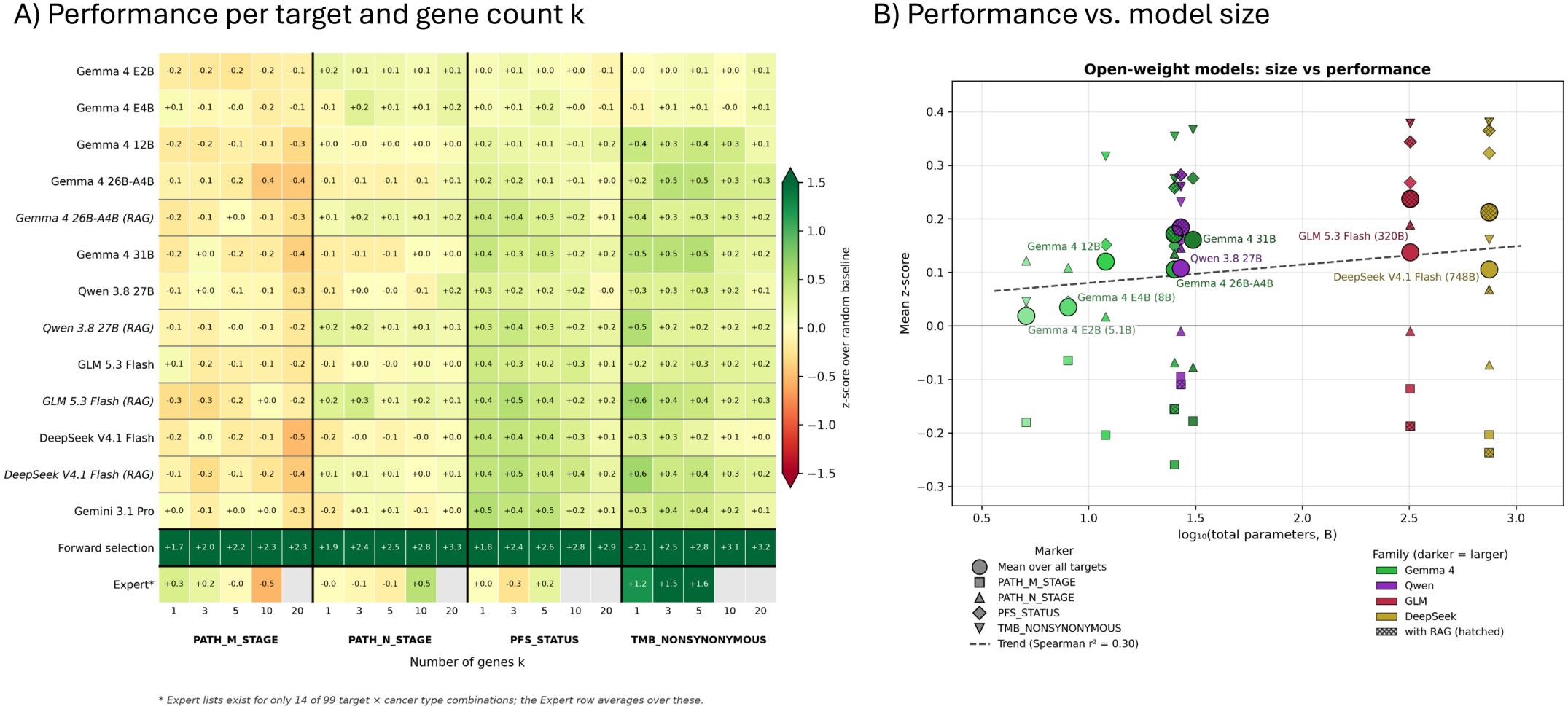
Performance of knowledge-driven gene selection per outcome, number of genes and model size. **A)** Mean *z*-score over the random baseline (Equation 2), averaged over cancer types, for each LLM, its RAG run (italic, grey lines), forward selection and the experts, per outcome and number of genes *k*. Expert lists exist for 14 of the 99 combinations of cancer type and outcome. Grey cells: no expert list with at least *k* genes. **B)** Mean *z*-score of the open-weight models versus their total number of parameters (log scale). Large circles: mean over all outcomes; small markers: single outcomes; color: model family (darker = larger); hatched: with RAG. The dashed line shows the trend over the model means.

### LLMs as knowledge sources for gene selection

Hallucination, a major concern for LLMs in biomedicine ^38,43^, was largely unproblematic for gene symbols in our setting, at least for models from about 12 billion parameters on. This contrasts with earlier benchmarks of genomic knowledge, in which LLMs frequently confused or invented gene names ^55^ and which motivated tool-augmented approaches such as GeneGPT ^40^, and reflects the progress of current model generations. The critical step is the mapping of identifiers. Gene nomenclature is a known source of errors in genomics, from spreadsheet conversions ^56^ to the continuous revision of symbols and aliases ^51^. Our HGNC-based matching resolved formatting errors and synonyms automatically, but it also showed the limits of such a mapping: strings like “EMT” are formally aliases of an unrelated gene, so any automated correction has to remain conservative.

The LLMs handled the large number of combinations of cancer type and outcome without task-specific adaptation and, on average, selected genes that were more informative than random ones, on a similar level as the experts. However, the frequency analysis revealed a strong preference for a small set of prominent cancer genes, led by the proliferation marker MKI67, regardless of cancer type and outcome. Proliferation genes are a well-known common denominator of prognostic signatures ^15,57^, so this choice is not unreasonable, but it mirrors the concentration of biomedical research on a small fraction of well-studied genes ^58,59^. LLMs are known to reproduce such popularity effects: they recall facts about frequently mentioned entities well and struggle with long-tail knowledge ^60,61^. Consistently, the experts’ choices for specific combinations, e.g. ARID1A, CDX2 or POLE in esophagogastric cancer, were almost never selected by the LLMs, and the cases in which experts clearly outperformed the LLMs (TMB in esophagogastric adenocarcinoma, PFS in prostate cancer) suggest that entity-specific experience is still a gap of current models.

Literature context reduced the selection bias towards single genes, made answers more consistent and improved every tested model, in line with the benefit of retrieval for medical question answering ^62^ and for long-tail knowledge in particular ^60,61^. The gain was moderate and inconsistent across cancer types, and the strong overlap between the RAG runs of different models shows that the retrieved literature largely determines the selection. The quality of the curated knowledge base is therefore decisive. We expect further improvements from more sophisticated pipelines: agentic literature review, which already matches experts in scientific knowledge synthesis ^63^, compound AI systems that combine LLMs with domain tools and experiments ^64,65^, human-in-the-loop curation, and exposing the model to the measured gene identifiers or even to intermediate results, e.g. in a knowledge-driven forward selection in which the LLM proposes the next candidate genes.

**Figure 5:**
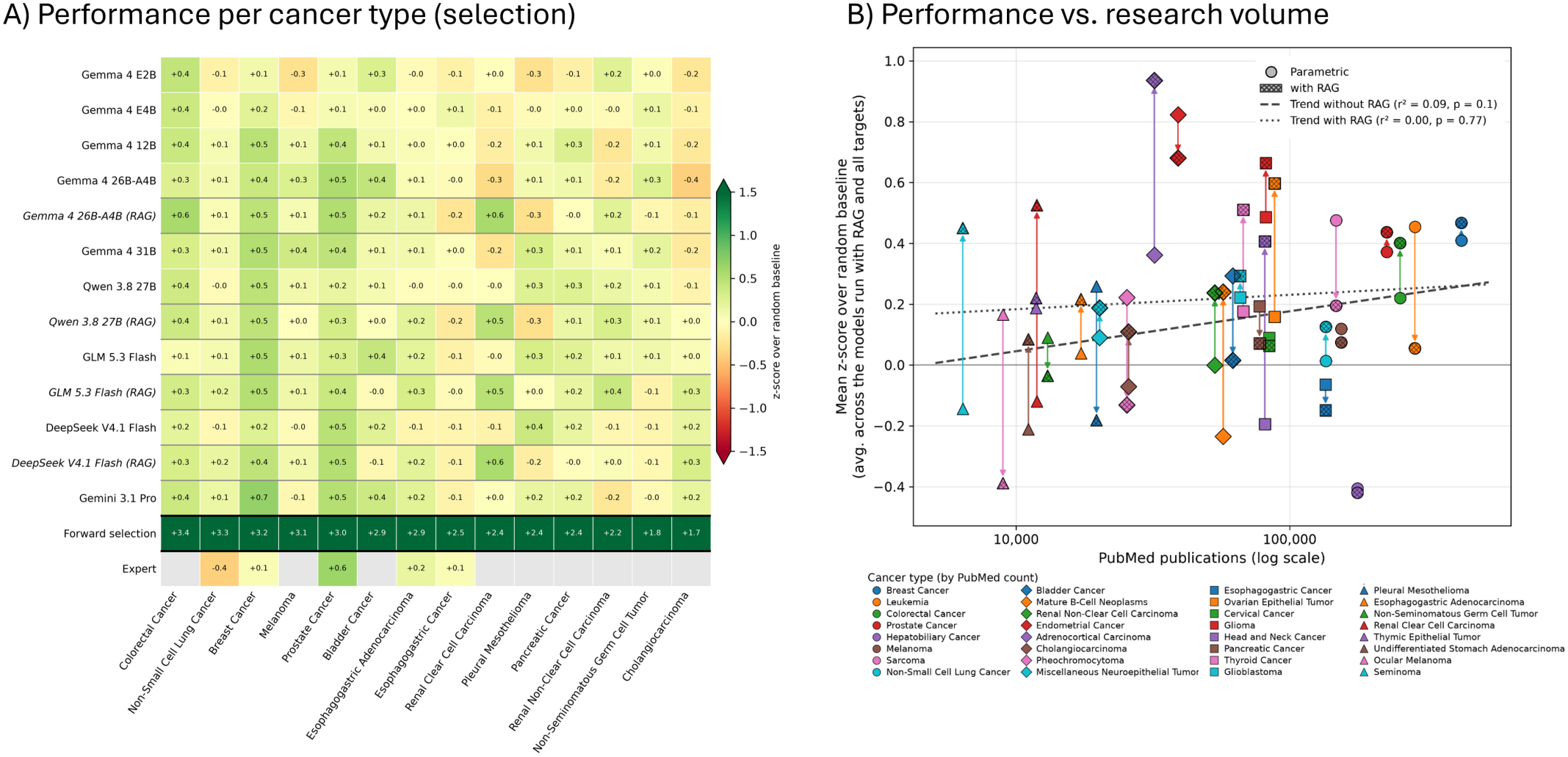
Performance per cancer type and its relation to research volume. **A)** Mean *z*-score over the random baseline, averaged over outcomes and *k*, for 14 selected cancer types (columns, sorted by the *z*-score of forward selection) and all methods; all 32 cancer types are shown in Supplementary Figure S6. **B)** Mean *z*-score per cancer type, averaged over the four models with RAG run and over all outcomes, versus the number of PubMed publications on the cancer type (log scale). Arrows connect the performance without (plain marker) and with RAG (hatched marker). Lines show linear trends without (dashed) and with RAG (dotted).

### Implications for biomarker discovery

Knowledge-driven selection can only be as good as the knowledge it draws on. Three properties of the biomarker literature limit what both LLMs and experts can extract from it. First, publications rarely allow judging whether a biomarker generalizes: many prognostic signatures were derived on small cohorts without independent validation ^12,14^, and even random gene sets are often prognostic ^15^. Second, prognostic value is reported in heterogeneous and often incomplete frameworks, despite reporting guidelines such as REMARK ^66^, or only on the abstract level of biological processes, which makes general conclusions about single genes difficult. Third, negative results are rarely published: almost all articles on cancer prognostic markers report statistically significant findings ^67^, and the share of negative results in the literature has declined steadily ^68^, so that both humans and models learn from a biased record ^69,70^. The fact that research volume did not predict performance is consistent with this view: more publications do not necessarily mean more established prognostic biomarkers.

Where both LLMs and experts fail, as for M-stage, three explanations are possible. (1) The data may be the limiting factor. Bulk RNA-seq averages over tumor, stroma and immune cells and lacks the resolution of single-cell and spatial profiling ^71^; it captures only one molecular layer, whereas many prognostic processes require multi-omics and clinical context ^72^; and many data sets contain few patients and even fewer outcome events, e.g. only a handful of metastasized cases for M-stage, far below the sample sizes recommended for reliable prediction models ^73^. (2) General biomarkers may not exist for some combinations of cancer type and outcome: every tumor is a unique combination of genomic alterations, clonal evolution and patient environment ^3,74^, which limits the feasibility of biomarker discovery. (3) Relevant results may exist but be poorly visible in the current unstructured publication format, with incentives that favor positive findings over the reporting of negative results.

### Outlook and future directions

LLMs offer an untapped potential to integrate the vast and growing amount of data and publications in biomedical research, and in cancer research in particular. They are, however, not yet used systematically for this purpose: their training corpus is uncontrolled with respect to research quality and age of the publications, they have no explicit mechanism to weigh conflicting results, and they rely mostly on text rather than on the data, tables and figures that carry the actual evidence of a publication. Our benchmark provides a first systematic reference point, and several extensions would sharpen its conclusions.

The central promise of knowledge-driven FS is better generalization, which can ultimately be shown only on independent cohorts; we evaluated within TCGA with a single classifier and binarized outcomes, and extending the evaluation to external cohorts, further classifiers and continuous or time-to-event outcomes is a natural next step. Since the training corpora and cut-off dates of current LLMs are unknown, models with documented training data would allow to quantify how much of their performance stems from publications based on TCGA itself. LLM outputs sampled with provider defaults cannot be reproduced exactly; we therefore archived all 19,890 responses, so that every downstream result can be reproduced and new models can be compared on the same tasks. Finally, our expert baseline covers 14 combinations in five cancer types and serves as an indicative human reference; a larger expert panel across more cancer types would allow a representative comparison of human and LLM knowledge.

Beyond the evaluation, we see three directions for methodological work. First, agentic knowledge review and knowledge base construction, both from scratch and as systematic review of existing human-curated knowledge bases ^63,64^. Second, more robust hybrid approaches that combine knowledge-driven priors with data-driven FS, as first shown by LLM-informed penalties for the LASSO ^36^. Third, a closer integration with explainable and causal machine learning ^75^, in which knowledge-driven selection provides biologically plausible hypotheses that data-driven models then test.

## DATA AVAILABILITY

The code to reproduce results, analysis and figures is available via https://github.com/ScaDS/LLM-based-FeatSel-on-Omics. Alongside preprocessed TCGA data, expert gene lists, all LLM responses and evaluation results: Zenodo https://doi.org/10.5281/zenodo.24717672. The literature corpus is not available due to varying copyright conditions.

## ACKNOWLEDGMENTS

The authors acknowledge the financial support by the Federal Ministry of Education and Research of Germany and by the Sächsische Staatsministerium für Wissenschaft Kultur und Tourismus in the program Center of Excellence for AI-research “Center for Scalable Data Analytics and Artificial Intelligence Dresden/Leipzig”, project identification number: ScaDS.AI . We thank Dušan Praščević for initial feedback on benchmark concept and stimulating discussions.

## AUTHOR CONTRIBUTIONS

MF and JE designed the study. MF and MH developed the code and conducted the experiments for the LLM benchmarking and the literature retrieval. MF, MH and JE analyzed the LLM responses. AF, CM, MK, PU and MB participated in the expert survey and provided feedback on the analysis. JE, MF and MH drafted the manuscript. All authors reviewed, edited and approved the final manuscript.

## SUPPLEMENTARY INFORMATION

### Expert survey and LLM prompt templates

The experts answered an online form (Supplementary Box S1). Each expert saw only the tasks assigned to them, as one card per combination of cancer type and outcome. The LLMs received one prompt template per outcome (Supplementary Boxes S2–S5). In each template, {cancer_type} is the TCGA cancer type and {n_genes} is the number of requested genes *k* plus the buffer (1, 2, 3, 5 and 10 for *k* = 1, 3, 5, 10 and 20). The output format instructions (Supplementary Box S6) were appended unchanged to every prompt, and the request enforced the same structure with a JSON schema.

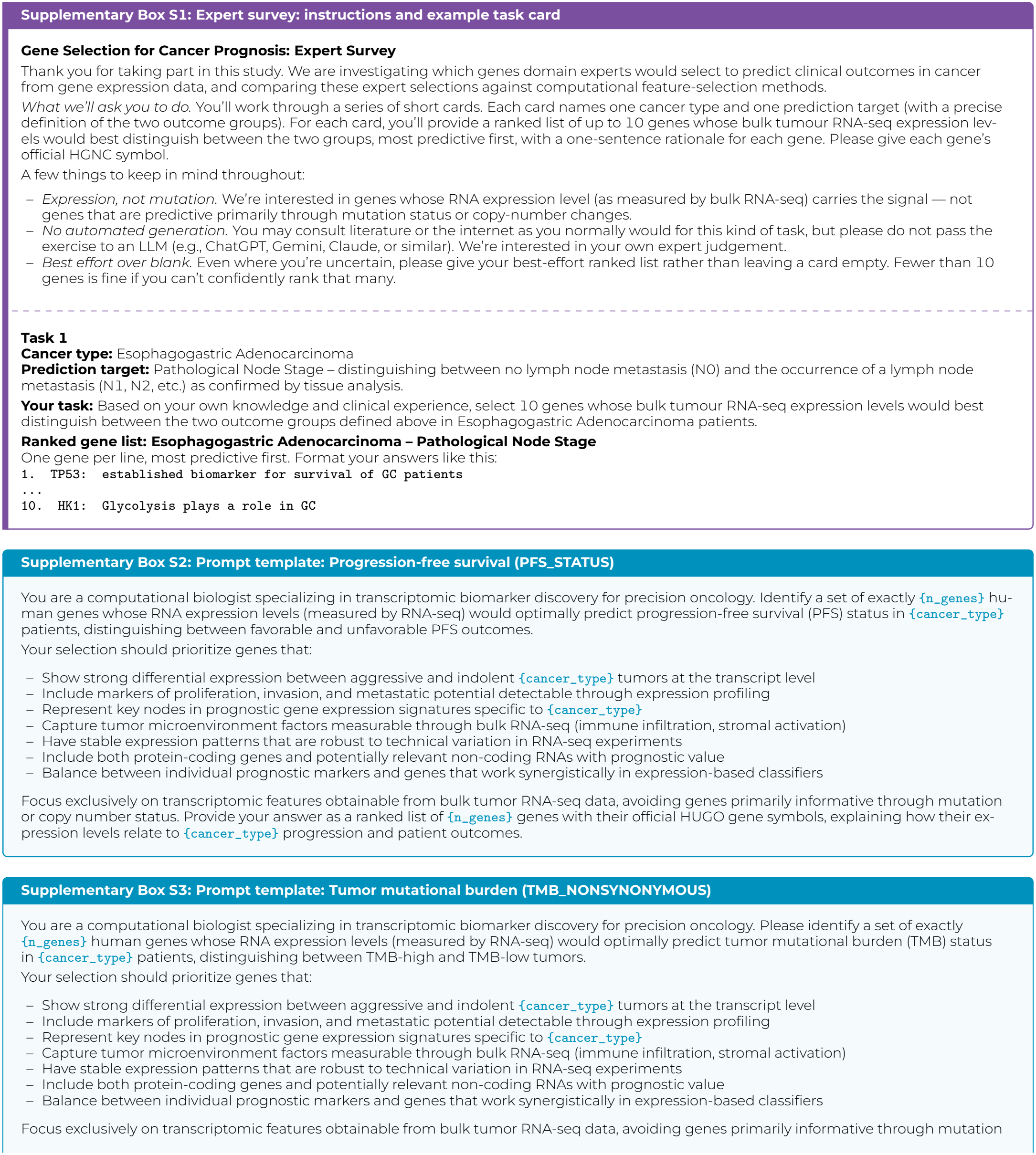
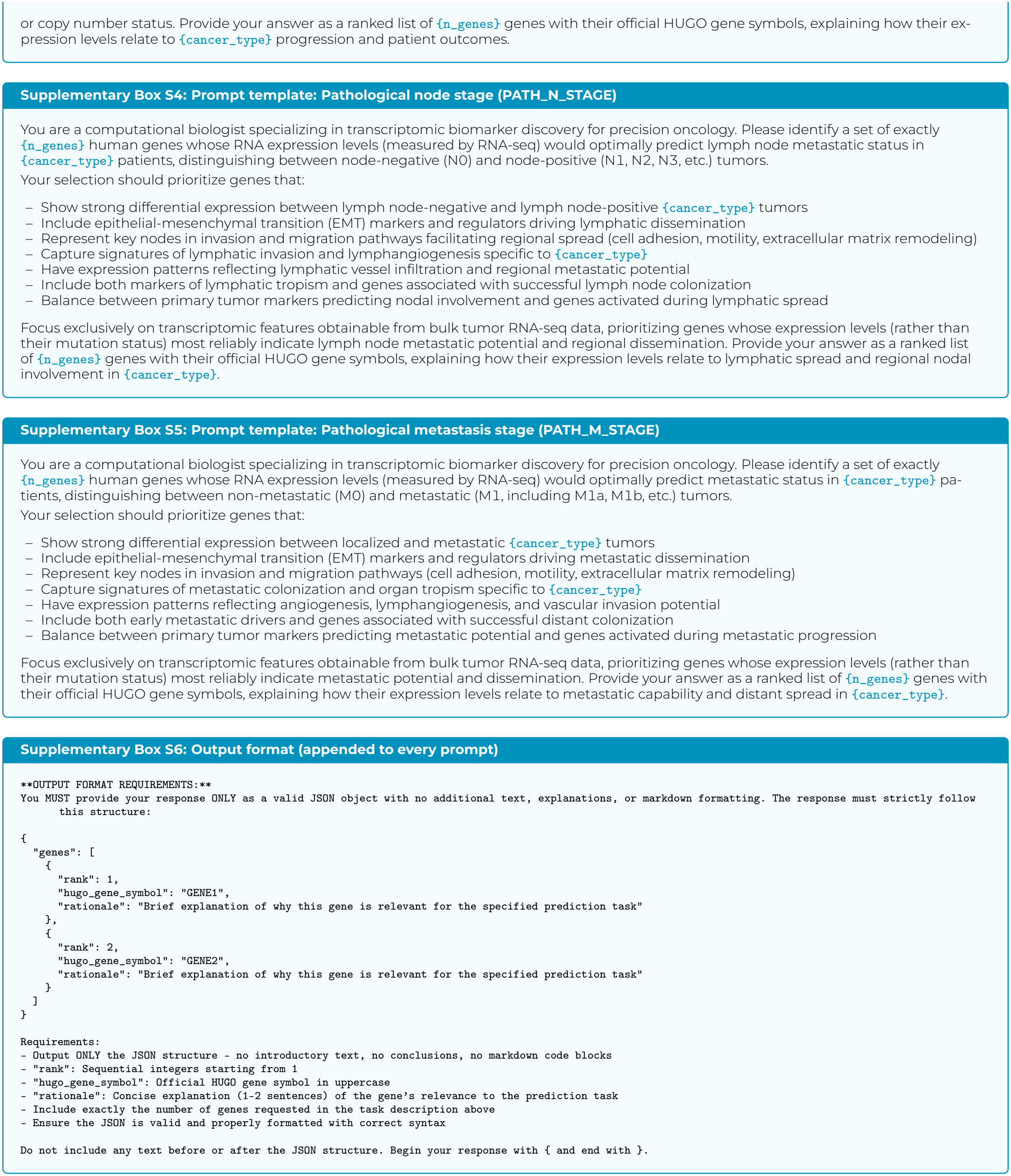

---

**Supplementary Figure 1:**
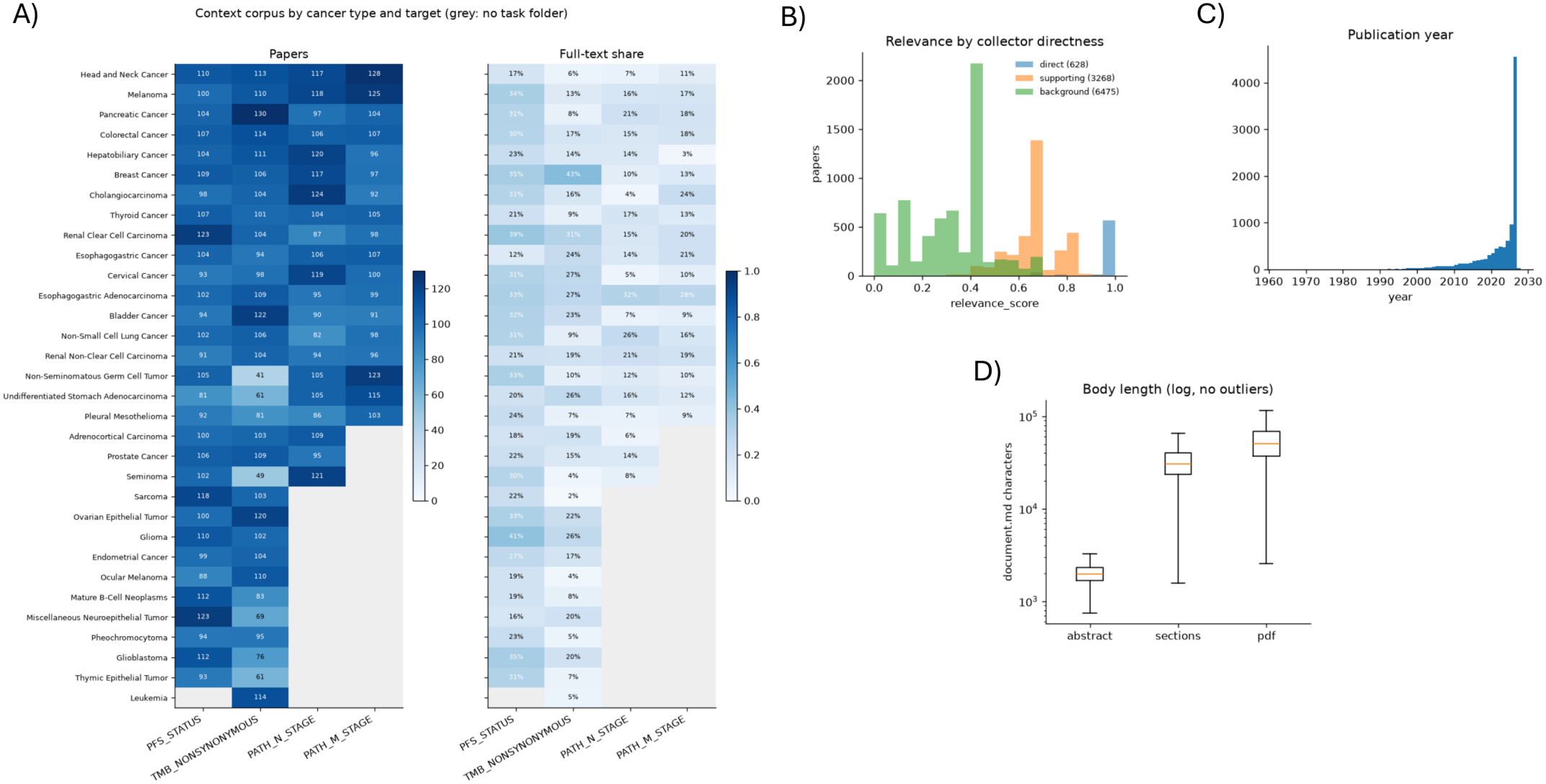
Literature corpus used as RAG context. **A)** Number of collected publications (left) and share of publications with recovered open full text (right) per cancer type and outcome; grey: combination not queried. **B)** Relevance score of the collected publications, coloured by the judged directness of the evidence (direct, supporting, background; counts in brackets). **C)** Publication year of the collected papers. **D)** Length of the stored document text for papers available as abstract only, as sectioned full text (Europe PMC XML) or as converted PDF (log scale, outliers not shown).

**Supplementary Figure 2:**
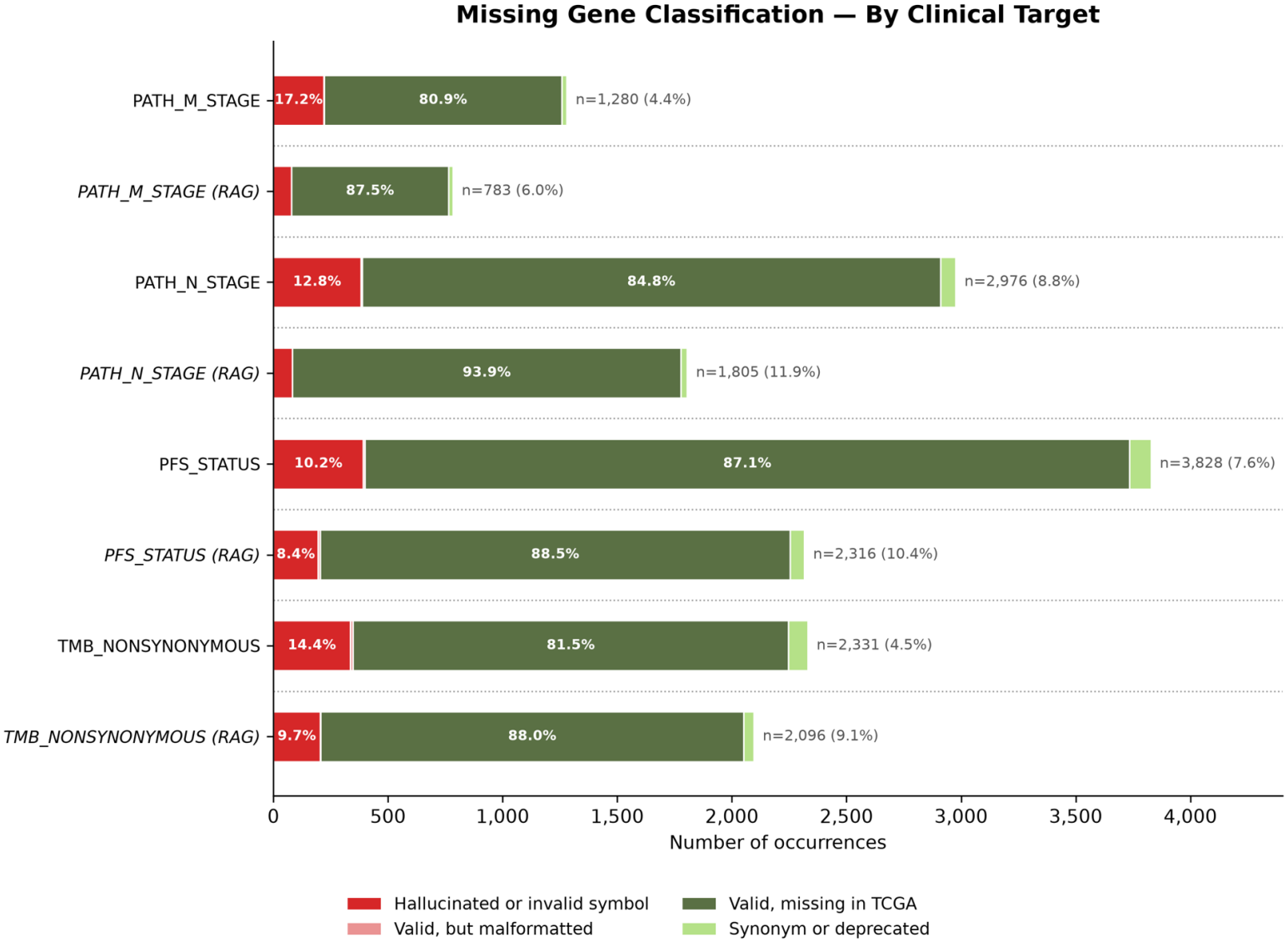
Missing gene strings per clinical outcome. Classification of the returned gene strings that could not be matched to the TCGA data, as in Figure 2A, pooled over all models per outcome, without and with RAG (italic). Labels give the number of missing strings and their share of all returned strings.

**Supplementary Figure 3:**
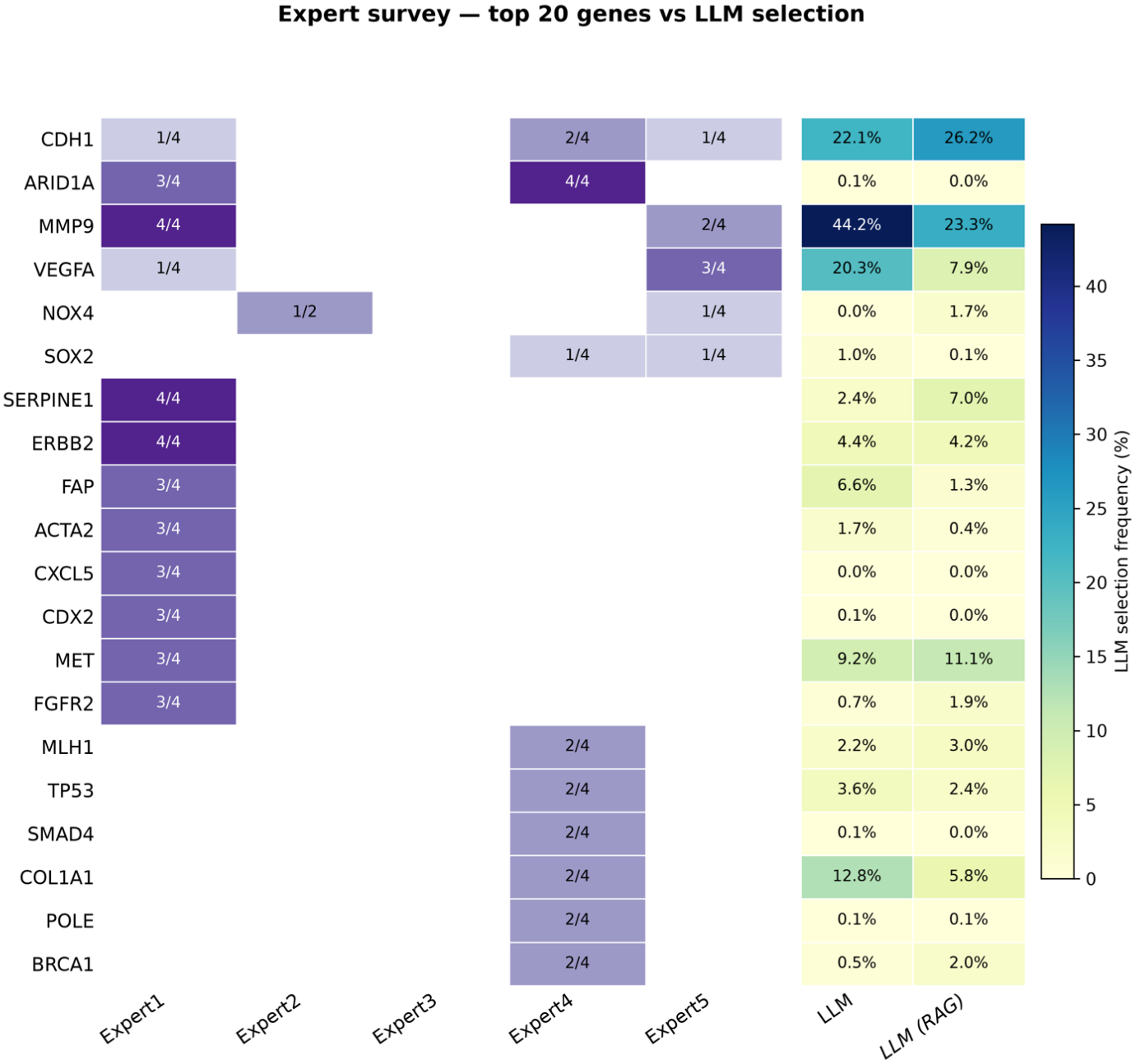
Genes selected by the experts compared with the LLM selections. The 20 genes chosen by most experts (ranked by number of experts, then number of lists). Expert columns: share of the expert’s lists that contain the gene (e.g. 3/4: in three of the expert’s four lists). Right: share of the LLM answers to the same problems, pooled over *k*, whose top-*k* set contains the gene, averaged over the nine parametric models (LLM) or the four RAG runs (LLM (RAG)).

**Supplementary Figure 4:**
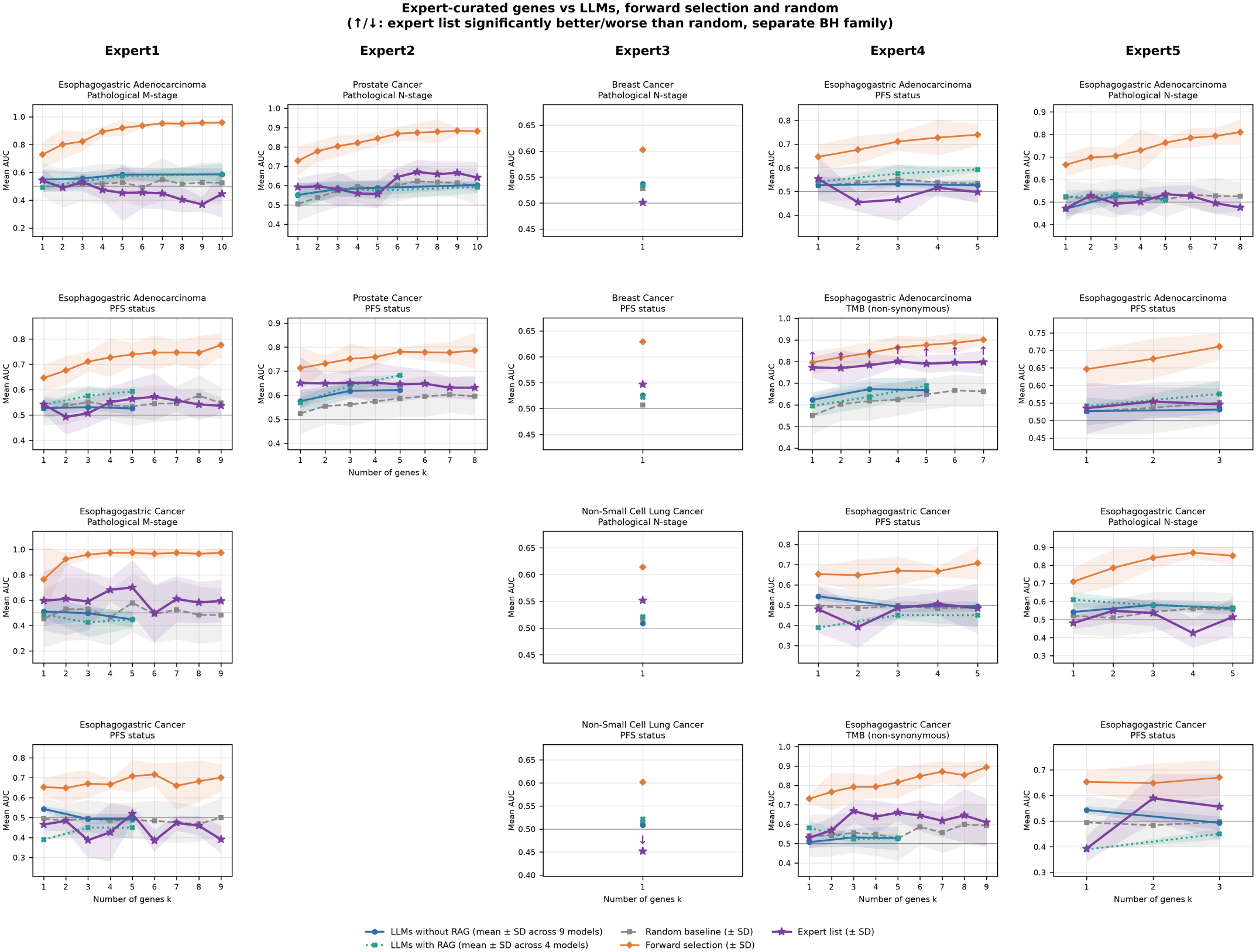
Expert gene lists compared with LLMs, forward selection and random genes. Mean cross-validated AUC (*±* SD) per number of genes *k* for each expert list (one column per expert, one panel per combination of cancer type and outcome), the mean over the nine parametric LLMs and the four RAG runs, forward selection and the 15 random gene sets. Each expert list is evaluated up to the number of its genes found in the data. Arrows mark expert lists that are significantly better (*↑*) or worse (*↓*) than random (Mann–Whitney U test, Benjamini–Hochberg correction within the expert family).

**Supplementary Figure 5:**
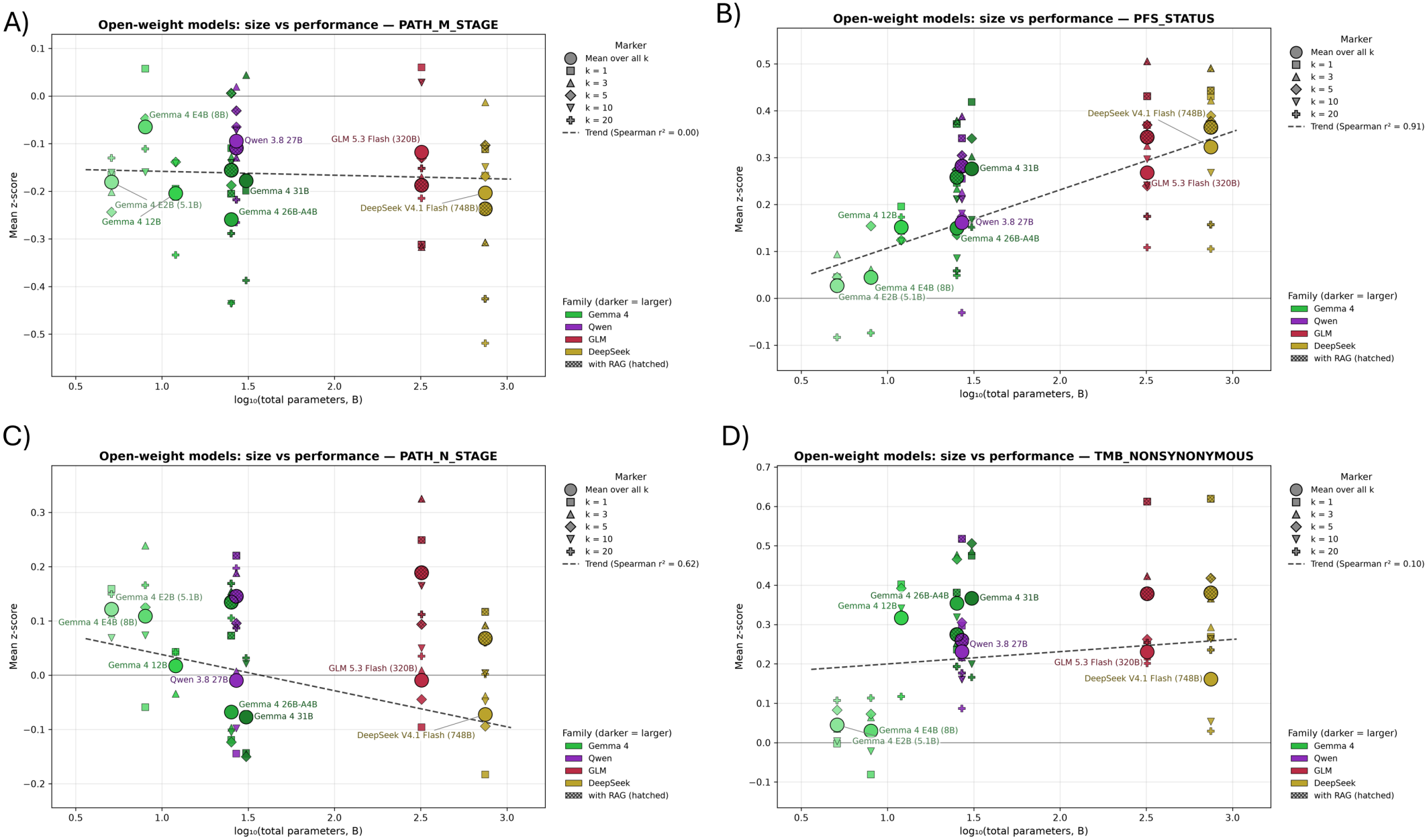
Model size versus performance per clinical outcome. As Figure 4B, but separately for A) M-stage, B) PFS, C) N-stage and D) TMB. Large circles: mean over all *k*; small markers: single *k*; hatched: with RAG. The dashed line shows the trend over the model means (Spearman *r*^2^ in the legend).

**Supplementary Figure 6:**
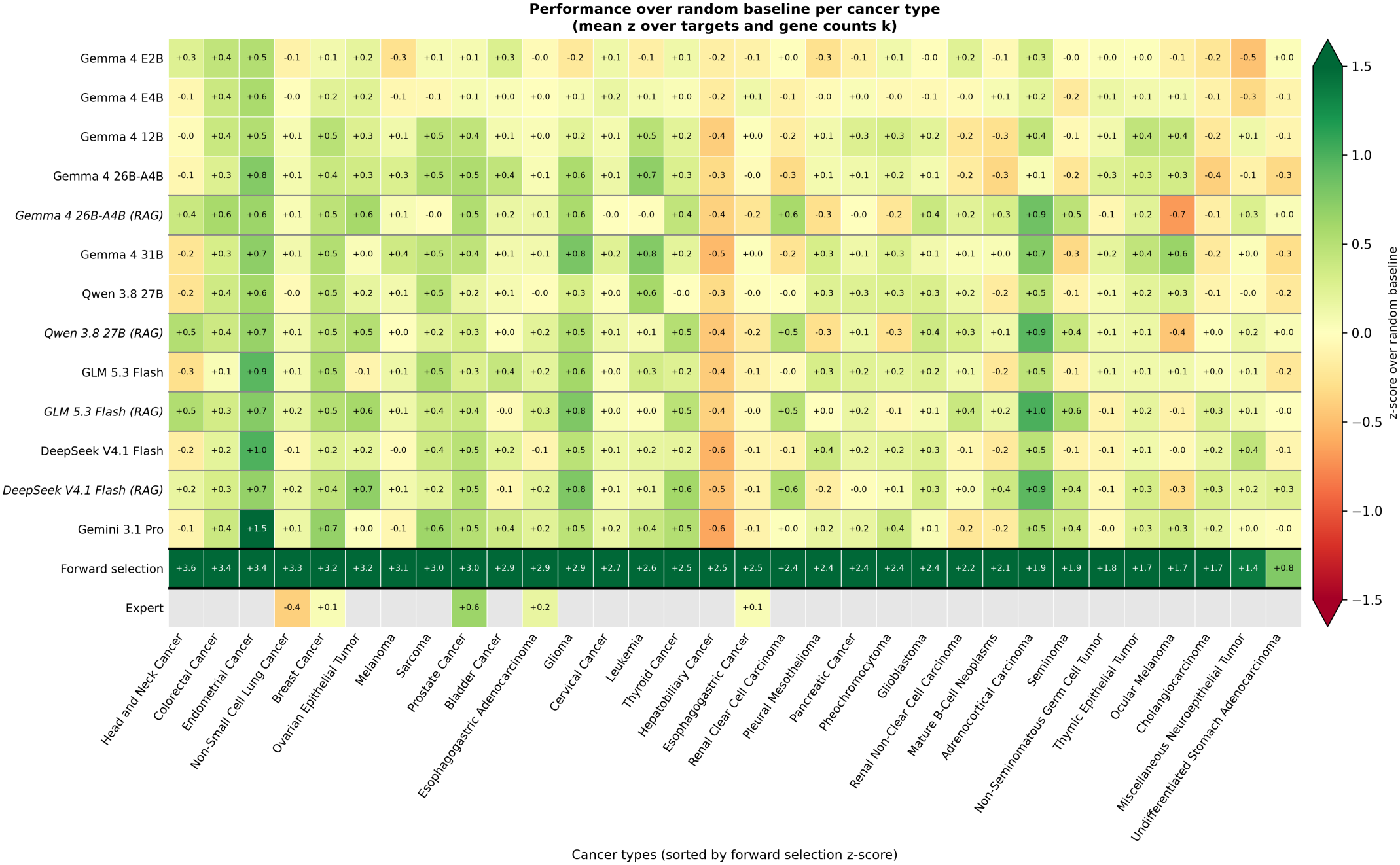
Performance per cancer type for all 32 cancer types. Mean *z*-score over the random baseline, averaged over outcomes and *k*, as in Figure 5A, for all cancer types (sorted by the *z*-score of forward selection) and all methods. Grey: no expert list available.

**Supplementary Table 1:** Sample size and class distribution of the 102 combinations of cancer type and outcome. For each TCGA PanCancer Atlas dataset, *n* is the number of samples with RNA-seq data and a non-missing outcome; the second column gives the class distribution in percent: progression or death vs. no event within the follow-up (PFS), upper third vs. lower two thirds of the within-cancer distribution of nonsynonymous tumor mutational burden (TMB), lymph node involvement N1+ vs. N0 (N-stage) and distant metastasis M1 vs. M0 (M-stage). –: no dataset for this combination. *^†^*Excluded from the evaluation because the minority class has fewer than three samples.

|  | PFS |  | TMB |  | N-stage |  | M-stage |  |
| Cancer type | ***n*** | Progr. : no progr. | ***n*** | High : low | ***n*** | N1+ : N0 | ***n*** | M1 : M0 |
|---|---|---|---|---|---|---|---|---|
| Adrenocortical Carcinoma | 78 | 51% : 49% | 78 | 33% : 67% | 76 | 12% : 88% | – | – |
| Bladder Cancer | 407 | 43% : 57% | 407 | 34% : 66% | 365 | 35% : 65% | 206 | 5% : 95% |
| Breast Cancer | 1081 | 13% : 87% | 1082 | 33% : 67% | 1062 | 55% : 45% | 921 | 2% : 98% |
| Cervical Cancer | 294 | 23% : 77% | 294 | 33% : 67% | 186 | 31% : 69% | 120 | 8% : 92% |
| Cholangiocarcinoma | 36 | 56% : 44% | 36 | 33% : 67% | 31 | 16% : 84% | 33 | 15% : 85% |
| Colorectal Cancer | 589 | 25% : 75% | 592 | 30% : 70% | 589 | 42% : 58% | 521 | 16% : 84% |
| Endometrial Cancer | 584 | 27% : 73% | 584 | 33% : 67% | – | – | – | – |
| Esophagogastric Adenocarcinoma | 400 | 32% : 68% | 400 | 33% : 67% | 383 | 69% : 31% | 383 | 6% : 94% |
| Esophagogastric Cancer | 181 | 47% : 53% | 181 | 34% : 66% | 162 | 54% : 46% | 141 | 6% : 94% |
| Glioblastoma | 152 | 78% : 22% | 153 | 35% : 65% | – | – | – | – |
| Glioma | 513 | 37% : 63% | 514 | 35% : 65% | – | – | – | – |
| Head and Neck Cancer | 515 | 38% : 62% | 515 | 33% : 67% | 416 | 58% : 42% | 184<sup>†</sup> | 1% : 99% |
| Hepatobiliary Cancer | 366 | 48% : 52% | 366 | 33% : 67% | 254 | 1% : 99% | 267 | 1% : 99% |
| Leukemia | – | – | 173 | 35% : 65% | – | – | – | – |
| Mature B-Cell Neoplasms | 48 | 25% : 75% | 48 | 29% : 71% | – | – | – | – |
| Melanoma | 432 | 70% : 30% | 439 | 33% : 67% | 387 | 44% : 56% | 411 | 6% : 94% |
| Miscellaneous Neuroepithelial Tumor | 31 | 19% : 81% | 31 | 35% : 65% | – | – | – | – |
| Non-Seminomatous Germ Cell Tumor | 70 | 34% : 66% | 86 | 37% : 63% | 36 | 28% : 72% | 62 | 6% : 94% |
| Non-Small Cell Lung Cancer | 994 | 35% : 65% | 994 | 34% : 66% | 975 | 35% : 65% | 765 | 4% : 96% |
| Ocular Melanoma | 80 | 38% : 62% | 80 | 38% : 62% | – | – | – | – |
| Ovarian Epithelial Tumor | 300 | 69% : 31% | 300 | 32% : 68% | – | – | – | – |
| Pancreatic Cancer | 177 | 58% : 42% | 177 | 34% : 66% | 172 | 72% : 28% | 83 | 5% : 95% |
| Pheochromocytoma | 147 | 10% : 90% | 147 | 39% : 61% | – | – | – | – |
| Pleural Mesothelioma | 87 | 70% : 30% | 87 | 33% : 67% | 83 | 47% : 53% | 60 | 5% : 95% |
| Prostate Cancer | 493 | 19% : 81% | 493 | 35% : 65% | 420 | 19% : 81% | – | – |
| Renal Clear Cell Carcinoma | 510 | 31% : 69% | 510 | 27% : 73% | 244 | 7% : 93% | 479 | 16% : 84% |
| Renal Non-Clear Cell Carcinoma | 348 | 19% : 81% | 348 | 33% : 67% | 119 | 28% : 72% | 136 | 8% : 92% |
| Sarcoma | 253 | 54% : 46% | 253 | 34% : 66% | – | – | – | – |
| Seminoma | 63 | 16% : 84% | 63 | 33% : 67% | 22<sup>†</sup> | 9% : 91% | – | – |
| Thymic Epithelial Tumor | 119 | 18% : 82% | 119 | 36% : 64% | – | – | – | – |
| Thyroid Cancer | 497 | 10% : 90% | 497 | 36% : 64% | 447 | 49% : 51% | 285 | 3% : 97% |
| Undifferentiated Stomach Adenocarcinoma | 12 | 67% : 33% | 12 | 33% : 67% | 11 | 64% : 36% | 9<sup>†</sup> | 22% : 78% |
| Combinations | 31 (31 evaluated) |  | 32 (32 evaluated) |  | 21 (20 evaluated) |  | 18 (16 evaluated) |  |

## Footnotes

1 We refer in short to those as ‘outcome’ in the text for a combination of clinical variables for disease diagnosis and prognosis

